# Eye movements predict object encoding quality and link it to alpha/beta oscillations

**DOI:** 10.64898/2026.12.08.772207

**Authors:** Lena Gissibl, Tobias Staudigl, Xiongbo Wu

**Affiliations:** School of Life Sciences, Technische Universität München, Germany; Department of Psychology, Ludwig-Maximilians-Universität München, Munich, Germany

**Keywords:** Memory, Encoding quality, Eye movements, Neural oscillations

## Abstract

To understand memory formation in humans, a standard approach is to track neural activity during encoding and relate it to later memory outcomes. Previous work has consistently shown that successful encoding is accompanied by alpha/beta desynchronization, and that this desynchronization scales with memory quality at test. Traditionally, this has been interpreted as a neural signature of information processing during encoding. However, encoding visual materials inherently involves active sampling through eye movements, a factor that has been largely overlooked, and recent evidence suggests that oculomotor behavior is tightly coupled with alpha/beta activity. Here, we asked whether eye movements directly reflect the quality of object encoding and help explain encoding-related alpha/beta dynamics. Participants encoded simple object images while eye movements and scalp electroencephalography were recorded simultaneously. Memory quality was later assessed using a recognition task that required participants to distinguish exact repetitions from perceptually similar lures as well as new objects. We found greater visual exploration during object encoding linearly predicted encoding quality and was associated with more pronounced alpha/beta power reductions. Finally, the posterior alpha/beta subsequent memory effect was largely accounted for when eye movements were considered. Together, these findings suggest that eye movements predict object encoding quality and are critical for interpreting alpha/beta power reductions during visual memory formation. More broadly, the current study extends prior evidence for coupling between the oculomotor system and alpha/beta dynamics to simple object-image encoding, supporting the view that the neural activity associated with memory encoding should be examined through the lens of oculomotor behavior.

**Significance Statement:** Neural activity during memory encoding is often interpreted as a direct marker of mnemonic processing. However, visual encoding also depends on eye movements, which determine how information is sampled. This study shows that eye movements during simple object encoding predict encoding quality and are closely associated with alpha/beta power reductions, a neural signature traditionally interpreted without explicit consideration of the oculomotor system. Importantly, the posterior alpha/beta subsequent memory effect was largely accounted for when eye movements were considered. These findings highlight the integral role of the oculomotor system in understanding neural activity associated with cognitive processes such as memory.

## 1. Introduction

Humans mainly rely on visual information to learn about the world. When visual material is encountered, efficient sampling of information is a prerequisite for successful encoding. In typical memory paradigms using visual materials, eye movements play a central role in memory formation by determining which information is sampled and when it is sampled (Henderson & Hollingworth, 1999; Wynn et al., 2019). Previous studies examining the relationship between eye movements and memory have shown that the extent of visual exploration is a robust indicator of memory formation, with more frequent eye movements consistently associated with better subsequent memory performance (Ryan & Shen, 2020; Voss et al., 2017). This relationship has been observed across different stimulus categories and remains constant across varying levels of visual complexity, from complex images such as scenes (Fehlmann et al., 2020; Loftus, 1972) to simpler images such as objects (Kafkas & Montaldi, 2011; Pertzov et al., 2009).

To assess the strength or success of encoding, typical paradigms involve testing studied materials after a delay and use memory performance to infer the quality of encoding process at study (Paller & Wagner, 2002). For example, trials can be classified according to whether a studied item is later successfully remembered or forgotten (Paller & Wagner, 2002; Wagner et al., 1999), and can be further evaluated based on the precision with which perceptual details of the encoded item are later retrieved (Stark et al., 2013, 2019). Electrophysiological studies have widely adopted this approach to identify neural activity during the initial encoding period that predicts subsequent memory outcomes. These studies have consistently reported robust modulations of low-frequency oscillatory activity during encoding, particularly in the alpha/beta frequency range at approximately 10–20 Hz. This phenomenon, termed the alpha/beta subsequent memory effect (SME; Hanslmayr et al., 2012), is typically characterized by a stronger reduction in alpha/beta power during encoding for items that are subsequently remembered compared with those that are forgotten (Griffiths et al., 2019; Hanslmayr et al., 2009; Karlsson et al., 2020). Traditionally, this relationship has been interpreted within the information processing via desynchronization framework, according to which reduced low-frequency power reflects a release from functional inhibition, thereby facilitating information processing within task-relevant neural assemblies (Hanslmayr et al., 2012, 2016; Jensen & Mazaheri, 2010; Klimesch, 2012). From this perspective, stronger alpha/beta desynchronization leads to more efficient and in depth processing of mnemonic content during encoding, forming richer stimulus-specific representations that can be retrieved at test (Griffiths et al., 2019; Karlsson & Sander, 2023; Martín-Buro et al., 2020; Karlsson et al., 2020).

Although these memory studies typically use visual materials, neural activity associated with learning process is often interpreted without explicitly considering the active role of eye movements. However, a growing volume of recent evidence suggests a close coupling between oculomotor behavior and neural activity (Liu et al., 2023; Popov, 2026; Staudigl et al., 2017; Wu et al., 2025). Eye movements have been shown to modulate alpha/beta power (Popov et al., 2021), and this relationship has been observed not only during tasks requiring large eye movements (Belyusar et al., 2013), but also for microsaccades during fixation (Liu et al., 2023) and even in the absence of retinal input (Popov et al., 2023). In the context of memory paradigms, recent work further suggests that posterior alpha/beta activity is coupled with eye movements during the formation of memory for scene images (Popov & Staudigl, 2023). Beyond correlational evidence, we recently showed that experimental manipulations of eye movements during image viewing directly modulate posterior alpha/beta power and that this modulation is dissociable from memory performance (Wu et al., 2025). These findings suggest that the relationship between encoding quality and alpha/beta power reductions, often interpreted primarily as a neural signature of information processing, could be understood through the lens of oculomotor behavior.

In the current experiment, we tested this view through examining the coupling between oculomotor behavior and alpha/beta activity using simple object images in a memory paradigm. We hypothesized that eye movements during image viewing would track encoding quality and be associated with the degree of alpha/beta power reduction during encoding. Participants encoded simple object images while eye movements and scalp electroencephalography (EEG) were simultaneously recorded. Using object pairs with perceptually similar images, we assessed encoding quality based on whether participants later recognized the encoded object and distinguished exact repetitions from similar lures. The results showed that eye movements were a strong predictor of encoding quality, with greater visual exploration associated with memory with higher precision at test. At the same time, eye movements were closely associated with alpha/beta power reductions during the study phase, indicating a tight coupling between oculomotor behavior and encoding-related neural dynamics. Finally, the observed alpha/beta SME was largely accounted for when eye movements were considered. Together, these findings highlight the critical role of eye movements in tracking encoding quality and in interpreting the functional significance of alpha/beta power reductions during visual memory formation in general.

## 2. Results

Thirty-two participants (16 female; age range: 21–32 years; M = 25.88, SD = 3.23) were recruited for the study. Two participants were excluded due to not completing the experiment, resulting in a final sample size of N = 30. Participants were instructed to encode a total of 288 object images and tested for the memory at a later test phase. Half of the images presented during encoding depicted consumable objects (edible), whereas the other half depicted non-consumable objects (non-edible; see Fig. 1A for examples). Each image was presented for 2.5 Sec at a size of 10 x 10 degrees of visual angle (dva), following a white central fixation cross (size: 1 x 1 dva; duration: 1.5 ± 0.2 Sec jitter). Participants were encouraged to encode each object image in details and then, when prompted, to respond whether the just-displayed object was edible or non-edible in a self-paced manner (Fig. 1B).

**Figure 1.**
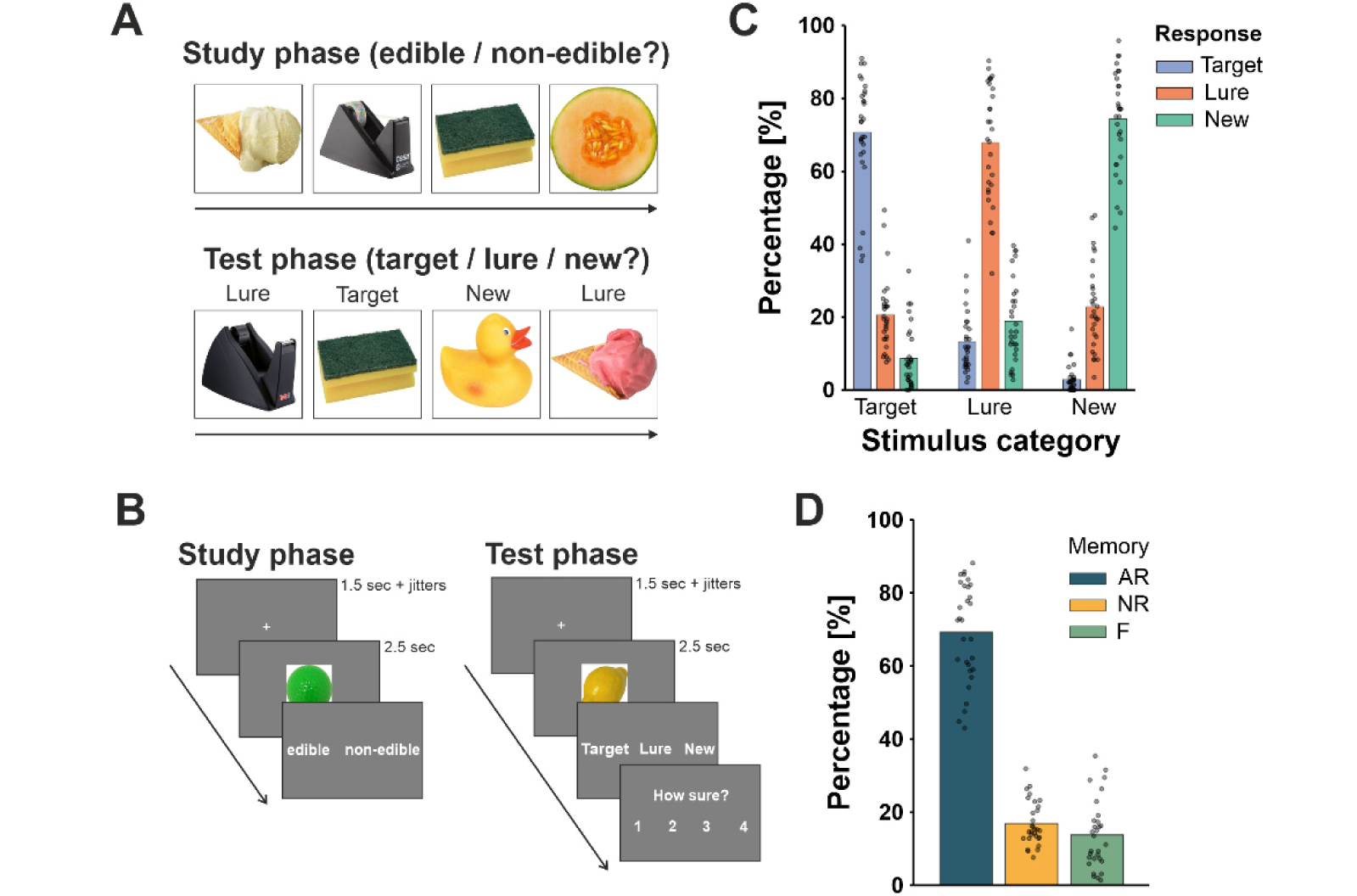
Experimental design and memory performance. (**A**) At study (top), participants viewed 288 object images (10 x 10 dva). Half of the images represented an edible object (e.g., the ice-cream or the melon), and the other half represented a non-edible object (e.g., the tape or the sponge). In the subsequent test phase (bottom), participants performed a recognition task with 432 object images. One-third of the images were the same images presented in the study phase (Target; e.g., sponge), one-third of the images were perceptually similar to those seen during the study phase, but differed in perceptual details (Lure; e.g., the tape and the ice-cream), and one-third of the objects were not presented during the study (New; e.g., the rubber duck). (**B**) At both study and test, object image was presented for 2.5 Sec, following a central white fixation cross (size: 1 x 1 dva; duration: 1.5 ± 0.2 Sec jitter). At study, participants were asked to indicate whether the object was edible or non-edible. At test, participants were asked to indicate whether the object was an exact repetition of an image presented during the study phase (Target), the same object but only perceptually similar image (Lure), or an object that was not shown before (New), as well as the confidence about the decision. (**C**) The response distribution at test separated by the correct stimulus category. On average, participants showed a high accuracy (M = 70.92%, SD = 11.22%) in identifying whether the image was a Target, Lure, or New object. (**D**) Encoding quality was assessed based on their responses involving old objects (Target & Lure). Accurately remembered (AR) trials were trials in which participants correctly identified an Target or Lure object (M = 69.28%, SD = 13.53%), Non-accurately remembered (NR) trials were those in which participants misjudged the Target as Lure or vice versa (M = 16.92%, SD = 6.02%), and Forgotten (F) trials were those participants failed to recognized an old object (i.e., responded New to either an Target or Lure object; M = 13.80%, SD = 9.40%).

In the test phase, participants viewed a total of 432 object images, stimuli’s size and duration was the same as in the study phase. Of these images, one-third (144 images) were identical to images presented during the study phase (Target), one-third depicted the same objects as those seen during the study phase but were perceptually similar rather than identical (Lure), one-third depicted objects that had not been presented during the study phase (New). Within each category, half of the images depicted edible objects and half depicted non-edible objects. After each stimulus presentation, participants were instructed to indicate via button press whether the image was an exact repetition of an image presented during the study phase (Target), a perceptually similar image of the same object (Lure), or an image of an object that had not been presented before (New; see Fig. 1A for examples & Methods for details). After providing the judgement, participants were asked to indicate the confidence level for the judgment on a scale from 1 to 4. The recognition and confidence decision were both self-paced.

To quantify the intrinsic memorability of the images used in the current study, we estimated the visual memorability of each image using MemNet (Khosla et al., 2015). This pre-trained convolutional neural network was applied to the full image set used in the current study, comprising 864 images in total, and returned a single memorability score for each image on a continuous scale from 0 to 1, with higher values indicating a greater likelihood that an image would be remembered (for details, see Methods). Across all images, the average memorability score was 0.885 (SD = 0.037). ‘Edible’ images showed significantly higher memorability scores (M = 0.889, SD = 0.035) than ‘non-edible’ images (M = 0.880, SD = 0.038; *t*_(862)_ = 3.59, *p* < 0.001). This pattern was consistent with participants’ memory performance: accuracy in correctly identifying old images as Targets or Lures was significantly higher for ‘edible’ images (72.04%, SD = 13.17%) than for ‘non-edible’ images (66.53%, SD = 15.06%; *t*_(29)_ = 3.66, *p* < 0.001). Importantly, however, there was no significant difference in memorability between the two perceptually similar images within each object pair, neither for ‘edible’ objects (*t*_(215)_ = –0.81, *p* = 0.42), nor ‘non-edible’ objects (*t*_(215)_ = –0.23, *p* = 0.82), indicating that the Target and Lure images were comparable in intrinsic stimulus memorability.

During the study phase, participants performed at ceiling in indicating whether each presented object was ‘edible’ or not (M = 98.97%, SD = 0.72%), thus no trials were excluded for subsequent analyses based on this criterion. At test, participants achieved an average accuracy of 70.92% (SD = 11.22%) in correctly identifying whether an object was a Target, Lure or New. When performance was separated by stimulus category at test (Fig. 1C), participants correctly recognized Target images in 70.72% of trials (SD = 15.26%), while 20.58% (SD = 9.90%) were misjudged as Lure and 8.70% (SD = 8.40%) as New. For Lure images, 67.85% (SD = 16.26%) were correctly recognized, whereas 13.26% (SD = 8.78%) were misjudged as Target and 18.89% (SD = 11.24%) as New. When New images were presented, 74.35% (SD = 13.59%) were correctly identified, while 2.85% (SD = 3.74%) and 22.89% (SD = 11.73%) were incorrectly categorized as Target or Lure images, respectively. To statistically evaluate whether recognition performance differed across stimulus categories, we conducted a repeated-measures ANOVA on correct identification accuracy for Target, Lure, and New images. This analysis revealed no significant effect of stimulus category (*F*_(2,58)_ = 2.10, *p* = 0.132), indicating comparable recognition performance across stimulus categories.

To assess encoding quality, we focused on participants’ performance on trials involving objects presented during encoding, namely exact repetitions of studied images (Target) or perceptually similar images of the same objects (Lure). Trials in which participants correctly identified Target or Lure were classified as Accurately remembered (AR) trials. Trials in which participants confused Target with Lure or vice versa were classified as Non-accurately remembered (NR) trials. These responses indicate that the object was correctly recognized as previously seen but without accurate memory for its perceptual details. Finally, trials in which participants failed to recognize a presented object (i.e., responded New to either Target or Lure) were classified as Forgotten (F) trials. On average, participants showed 69.28% (SD = 13.53%) of trials as AR trials, while 16.92% (SD = 6.02%) and 13.80% (SD = 9.40%) were classified as NR and F trials, respectively (Fig. 1D).

### 2.1. Exploratory behavior reflects encoding quality assessed at test

We first investigated whether the extent to which participants explored object images during encoding reflected memory quality assessed at test. To do so, we detected and extracted the saccades conducted during 2.5 sec of image encoding (see Methods & Supplementary Fig.1 for saccade parameters). The results showed that participants made significantly more saccades across multiple time windows when encoding object images associated with better memory performance at test (Fig. 2A, left; cluster-based permutation *F*-test, all cluster with p < 0.05, corrected for multiple comparisons across time). For trial-averaged saccade frequency, within-subjects polynomial contrasts across the three ordered levels of encoding quality, namely AR (M = 2.21/Sec, SD = 0.56), NR (M = 2.05/Sec, SD = 0.59), and F (M = 1.98/Sec, SD = 0.62) revealed a significant linear trend (*F*_(1,29)_ = 43.83, *p* < 0.001), whereas the quadratic contrast was not significant (*F*_(1,29)_ = 2.25, *p* = 0.144; Fig. 2A, right, ‘Pic Viewing’). Follow-up pairwise comparisons with Holm-Bonferroni correction showed that AR had significantly higher saccade frequency than both NR and F trials (both corrected *p’*s < 0.001). The difference between NR and F trials did not reach significance (corrected *p* = 0.062). Together with the significant linear contrast, these results indicate a graded decrease in saccade frequency from AR to NR to F trials. The same analysis showed no significant differences across encoding quality conditions for baseline saccade frequency, measured during the fixation period form –1 to 0 s preceding image onset (AR: M = 1.18/Sec, SD = 0.52; NR: M = 1.21/Sec, SD = 0.64; M = 1.18/Sec, SD = 0.55; linear contrast: *F*_(1,29)_ = 0.04, *p* = 0.849, quadratic contrast: *F*_(1,29)_ = 0.50, *p* = 0.487; Fig. 2A right, ‘Baseline’).

**Figure 2.**
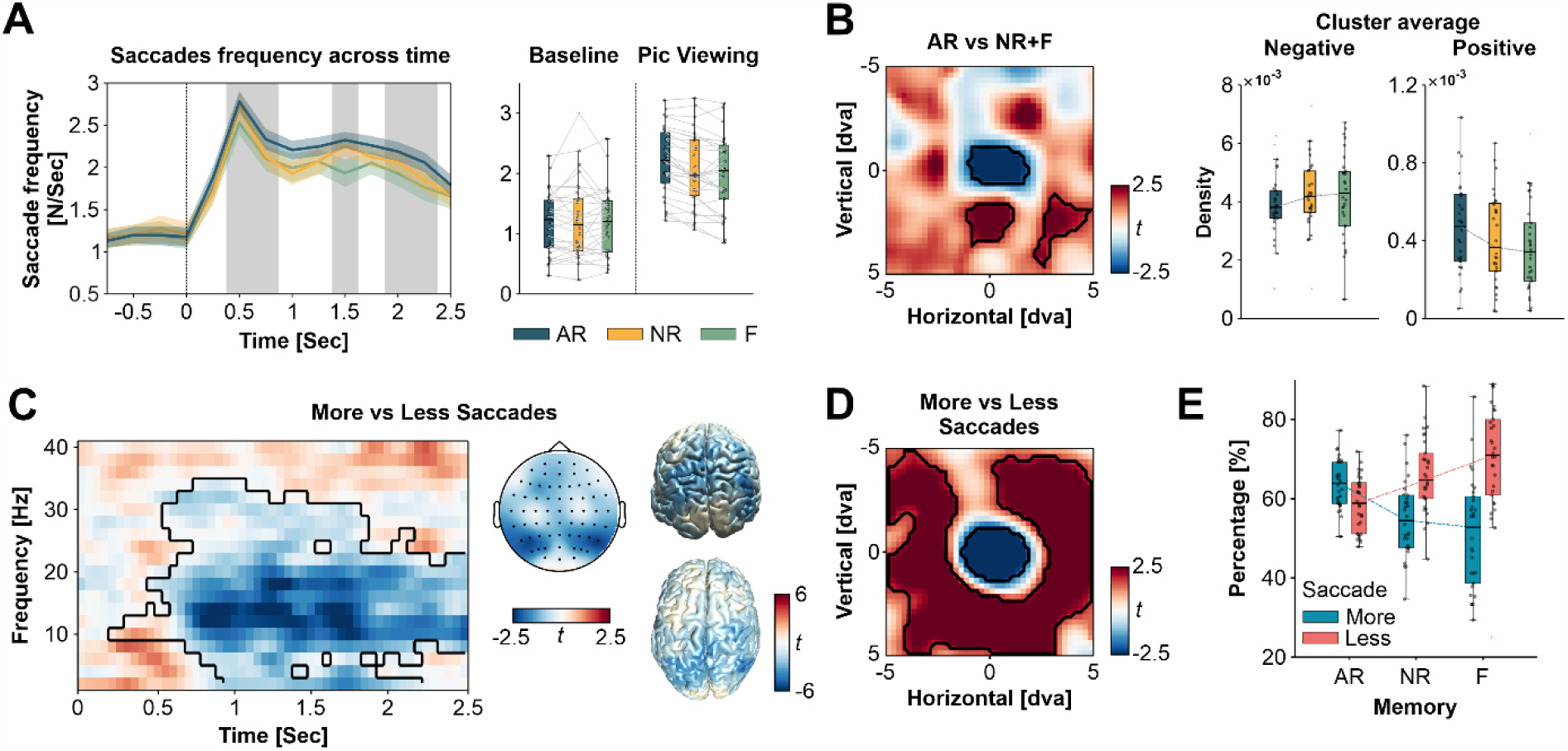
Eye movements link encoding quality to alpha/beta oscillations. (**A**) Time-resolved saccade frequency separated by encoding quality (left). Higher encoding quality was associated with increased saccade frequency across multiple time windows during object viewing (left). Trial-averaged saccade frequency (right) showed no significant difference across encoding quality during the baseline period from –1 to 0 Sec before image onset (linear contrast: *F*_(1,29)_ = 0.04, *p* = 0.849, quadratic contrast: *F*_(1,29)_ = 0.50, *p* = 0.487). However, during object viewing, saccade frequency decreased linearly from AR to NR to F (linear contrast: *F*_(1,29)_ = 43.83, *p* < 0.001, quadratic contrast: *F*_(1,29)_ = 2.25, *p* = 0.144). (**B**) Gaze density contrasts showed that AR trials were associated with reduced gaze density in the center of the image and increased gaze density in surrounding image regions. Average gaze density within the significant central cluster increased linearly from AR to NR to F trials (linear contrast: *F*_(1,29)_ = 7.38, *p* = 0.011, quadratic contrast: *F*_(1,29)_ = 2.86, *p* = 0.102). Conversely, average gaze density within the significant surrounding clusters decreased linearly from AR to NR to F trials (linear contrast: *F*_(1,29)_ = 22.45, *p* < 0.001, quadratic contrast: *F*_(1,29)_ = 0.05, *p* = 0.824). (**C**) Objects viewed with more saccades were associated with a significant greater alpha/beta power reduction as compared to objects viewed with fewer saccades, and source localization highlighted the effect at posterior brain regions (right; *p* < 0.05, two tailed). (**D**) Gaze density contrasts showed that trials with more saccades had significantly more exploration around the object image and less focus on the center. (**E**) Trial distributions within each encoding quality. The percentage of more saccade trials decreased linearly with lower encoding quality (linear contrast: *F*_(1,29)_ = 29.74, *p* < 0.001, quadratic contrast: *F*_(1,29)_ = 1.61, *p* = 0.214). The opposite pattern was observed for fewer saccade trials, which became more dominant as encoding quality decreased (linear contrast: *F*_(1,29)_ = 26.84, *p* < 0.001, quadratic contrast: *F*_(1,29)_ = 0.77, *p* = 0.387). Note that trials with saccade counts equal to the median split criterion were included in both the more and fewer saccade conditions. (**A-D**) Significant clusters, corrected using a cluster-based permutation test (*p* < 0.05, two tailed), are indicated by grey regions or black contours. In all boxplots, the central mark is the median across participants and the edges of the box are the 25^th^ and 75^th^ percentiles. Grey dots represent individual data points.

We next evaluated how the visual exploration pattern was associated with the encoding quality assessed at test. To do so, we calculated the gaze distribution for each trial by extracting the horizontal and vertical gaze positions throughout 2.5 Sec of image encoding and binned into two-dimensional (2-D) array aligned with the size of the object image. The gaze array of each trial was further normalized to the total gaze counts and smoothed using a 2-D Gaussian filter (see Methods). The resulting gaze density array reflected the spatial distribution of gaze positions across the image during encoding. Trials were grouped according to whether they were accurately remembered (AR) or not accurately remembered/forgotten (NR or F). A non-parametric cluster-based permutation test was then applied to assess differences in gaze density between the two conditions (see Methods). This analysis revealed significant differences in gaze distribution patterns: compared with NR and F trials, AR trials showed reduced gaze density in the center of the image and increased gaze density in surrounding image regions (Fig. 2B, left; all clusters *p* < 0.05, two-tailed, corrected for multiple comparisons across space). To further explored the gaze density across three encoding quality conditions, we calculated trial-level average gaze density value within the detected clusters, separately for the negative and positive clusters. For the negative cluster, corresponding to regions where gaze density was lower for AR than for NR/F trials, within-subjects polynomial contrasts revealed a significant linear trend, with gaze density increasing from AR to NR to F (*F*_(1, 29)_ = 7.38, *p* = 0.011). The quadratic contrast was not significant (*F*_(1, 29)_ = 2.86, *p* = 0.102). A reversed pattern was observed for the positive clusters, corresponding to regions where gaze density was higher for AR than for NR/F trials. Here, gaze density showed a significant linear decrease from AR to NR to F (*F*_(1, 29)_ = 22.45, *p* < 0.001), whereas the quadratic contrast was not significant (*F*_(1, 29)_ = 0.05, *p* = 0.824; Fig. 2B right). Together, these results indicate a graded relationship between gaze distribution and encoding quality. Central gaze density increased linearly from AR to NR to F trials, whereas gaze density in surrounding image regions decreased linearly across the same ordered levels of encoding quality. In other words, higher-quality encoding was associated with reduced central fixation and greater exploration of surrounding image regions.

Additionally, we evaluated the extent to which intrinsic image properties and eye movements contributed to encoding quality by constructing mixed-effects models (see Methods). These analyses showed that the memorability score of the object images did not significantly predict encoding quality, whereas saccade count was a significant positive predictor, with more saccades during encoding associated with better encoding quality (see Supplementary Fig. 2A-C). We further tested whether intrinsic image memorability systematically influenced exploratory behavior across participants. Image memorability did not significantly predict saccade count during viewing (Supplementary Fig. 2D). Together, these findings indicate that eye movements provide a reliable indicator of encoding quality, and that the observed relationship between visual exploration and memory was not driven by the intrinsic properties of the stimuli themselves.

### 2.2. Alpha/beta power reductions are modulated by exploratory behavior

Having shown that eye movements during encoding tracked encoding quality evaluated at test, we next examined whether these oculomotor dynamics were accompanied by changes in neural oscillatory activity. This is motivated by recent evidence that eye movements are strongly coupled with neural activity during scene viewing, particularly in the alpha/beta frequency range (Popov & Staudigl, 2023; Wu et al., 2025). We therefore asked whether such coupling could also be observed during simple object-image encoding. To do so, we computed time-frequency representations (TFRs) of EEG signals time-locked to object image onset, spanning 2–40 Hz in 2 Hz steps (Methods). Power estimates were averaged across trials median-split by saccade counts for each subject and baseline-corrected to the pre-stimulus interval [-1, –0.25] Sec. We found that object images associated with more saccades (M = 2.62/Sec, SD = 0.55) were associated with a significantly stronger reduction in alpha/beta power as compared to trials with fewer saccades (M = 1.68/Sec, SD = 0.63; Fig. 2C; *p* < 0.05, two-tailed, corrected for multiple comparisons across time, frequency and sensors). Source reconstruction revealed posterior brain regions showing the strongest effect (Fig. 2C, right). To complement the understanding of exploratory behavior for trials with more as compared to fewer saccades, we contrasted the gaze density between the two conditions and found that trials with more conducted saccades had significantly more exploration around the object image and less fixation on the center (Fig. 2D, two clusters with *p* < 0.05, two-tailed, corrected for multiple comparisons across space). Furthermore, the proportion of more-saccade trials showed a clear linear pattern across encoding quality conditions (Fig. 2E). AR trials contained the highest proportion of more-saccade trials, followed by NR and F trials, as confirmed by a significant linear contrast (*F*_(1,29)_ = 29.74, *p* < 0.001) and a non-significant quadratic contrast (*F*_(1,29)_ = 1.61, *p* = 0.214). Conversely, fewer-saccade trials showed the opposite pattern, with their proportion increasing linearly from AR to NR to F trials (linear contrast: *F*_(1, 29)_ = 26.84, *p* < 0.001; quadratic contrast: *F*_(1, 29)_ = 0.77, *p* = 0.387).

Together, these results suggest exploratory behavior is closely associated with encoding quality and is accompanied by modulations in alpha/beta oscillatory activity. The observed coupling between eye movements and alpha/beta activity is consistent with recent evidence linking oculomotor behavior to neural oscillations, and extends this relationship to a simple object-image encoding paradigm.

### 2.3. Alpha/beta subsequent memory effect is associated with exploratory behavior

Having shown that eye movements were closely associated with encoding quality and modulated alpha/beta activity during encoding, we next asked whether current study also reflected the canonical alpha/beta SME, and to what extent this effect was associated with eye movements. We first examined the alpha/beta SME by contrasting the TFRs between accurately remembered trials (AR) as compared to trials with lower encoding quality (AR + F). The approach for baseline correction and trail-balancing was kept identical to the previous analysis. For statistical evaluation, we focused the cluster-based analysis on posterior electrodes, in line with previous studies consistently reporting alpha/beta SMEs over posterior regions (Griffiths et al., 2021; Hanslmayr et al., 2009; Karlsson et al., 2020). As a control analysis, we repeated the same cluster-based analysis without restricting the analysis to posterior electrodes, this whole-scalp analysis did not reveal a significant cluster (see Supplementary Fig. 3A).

The posterior cluster-based analysis revealed a significant alpha/beta SME, consistent with previous findings. Source reconstruction further confirmed that the effect was primarily localized to posterior brain regions (Fig. 3A). Next, we extracted the trial-level average alpha/beta power within the identified cluster and grouped trials according to the three encoding-quality conditions: AR, NR, and F. Within-subjects polynomial contrasts revealed a significant linear trend (*F*_(1,29)_ = 5.61, *p* = 0.025) as well as a significant quadratic trend (*F*_(1,29)_ = 11.14, *p* = 0.002), indicating that alpha/beta power varied with encoding quality but did not follow a purely linear pattern.

**Figure 3.**
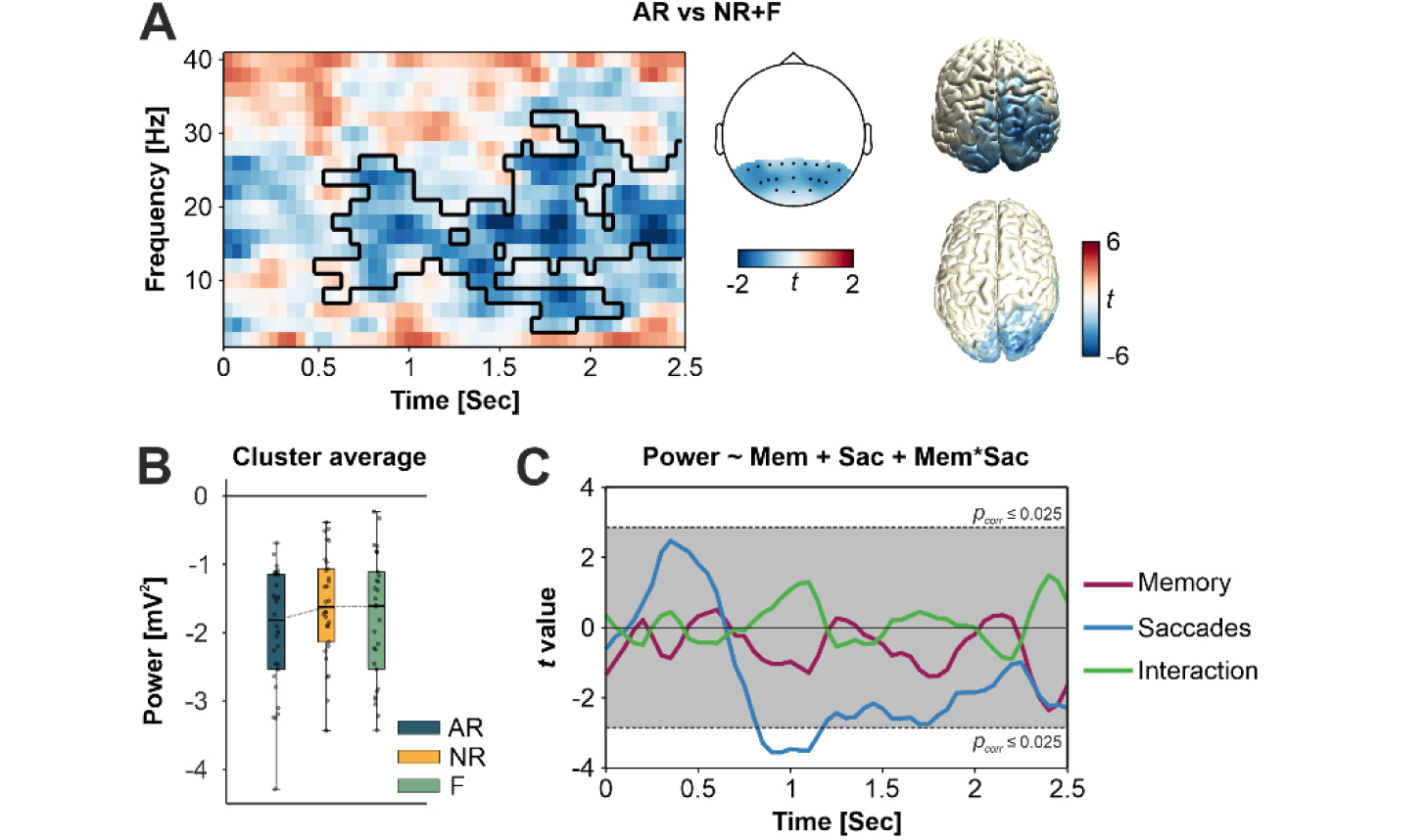
Posterior Alpha/Beta subsequent memory effect is associated with eye movements. (**A**) During image viewing, AR trials were associated with a significant greater alpha/beta power reduction as compared to trials with lower encoding quality (NR or F). Source localization indicated that this effect was localized to posterior brain regions (right; *p* < 0.05, one-tailed). (**B**) Higher encoding quality was associated with a greater reduction in the averaged alpha/beta power within the identified SME cluster. Polynomial contrasts revealed both a significant linear trend (*F*_(1,29)_ = 5.61, *p* = 0.025) and a significant quadratic trend (*F*_(1,29)_ = 11.14, *p* = 0.002). (**C**) A linear mixed-effects model predicting trial-level average alpha/beta power within the identified SME cluster from encoding quality, saccade count, and their interaction showed that saccade count significantly predicted alpha/beta power around 1 Sec after image onset and survived FDR correction.

To assess the joint contribution of encoding quality and eye movements to the identified alpha/beta SME, we conducted a linear mixed-effects model (LMM; see Methods) including encoding quality (coded as 0 for F, 1 for NR, and 2 for AR), saccade count, and their interaction as predictors of trial-level alpha/beta power (see Methods). This analysis showed that saccade count significantly predicted alpha/beta power, with the strongest effect occurring around 1 Sec after image onset. In contrast, neither encoding quality nor the interaction between encoding quality and saccade count survived FDR correction across the encoding period. As a control analysis, we repeated the same analysis over frontal electrodes (see Methods). No effects survived the significance threshold in this region, suggesting that the observed association between saccade count and alpha/beta power was primarily expressed over posterior brain regions (Supplementary Fig. 3B).

## 3. Discussion

The current study examined the role of oculomotor behavior in memory formation when participants viewed object images and assessed the quality of memory by testing the precision of remembered perceptual details. Using simultaneous eye-tracking and EEG recordings, we found that eye movements reliably track encoding quality, with a linear increase in saccade count leading to memory with greater precision evaluated at test. At the same time, trials with a greater degree of visual exploration were associated with greater alpha/beta power reductions. Lastly, we found that the posterior alpha/beta SME was primarily accounted for when taking eye movements into account. Together, the results suggest that the relationship between encoding quality and alpha/beta neural oscillations is best understood through the lens of oculomotor behavior.

In the current experiment, we adopted a stimulus set and recognition-memory task that were sensitive to the precision of memory assessed at test (Brady et al., 2008; Stark et al., 2013, 2019). Specifically, each object was represented by a pair of perceptually similar images. This design allowed us to evaluate memory quality beyond classic old/new recognition, because participants had to rely on perceptual details to distinguish an exact repetition from a similar lure of the same object. Such paradigms are considered sensitive measures of mnemonic discrimination and pattern separation, processes that are thought to rely on efficient hippocampal function (Kirwan & Stark, 2007; Yassa & Stark, 2011). Using this approach, we found that the precision of memory representations formed during encoding was closely tracked by oculomotor behavior during image viewing, with greater visual exploration increasing linearly with encoding quality. This finding aligns with the broad literature linking eye movements to subsequent memory outcomes. A robust positive relationship between visual exploration and memory has been repeatedly shown across different types of stimuli, including faces (Henderson et al., 2005; Olsen et al., 2016), objects (Kafkas & Montaldi, 2011; Molitor et al., 2014; Pertzov et al., 2009), scenes (Broers et al., 2022; Fehlmann et al., 2020; Loftus, 1972; Popov & Staudigl, 2023; Wu et al., 2025), and text (Sereno & Rayner, 2003). The present findings further show that visual sampling patterns not only predict whether an item is remembered, but also track the fidelity with which perceptual details are encoded, consistent with recent evidence showing that gaze patterns provide a sensitive measure of lure discrimination and predict subsequent memory quality (Amer et al., 2026). This suggests that visual exploration itself constitutes a reliable read-out of memory formation processes at study (Johansson et al., 2022; Voss et al., 2017).

At the neural level, the current study is in line with the previous evidence reporting a close relationship between alpha/beta power elicited during memory formation and the memory outcome. The degree of alpha/beta power reductions have been shown to predict the subsequent memory outcome (Fellner et al., 2013; Griffiths et al., 2021; Long et al., 2014; Noh et al., 2014; Sander et al., 2020), and to correlate with quality or specificity of stimulus-specific mnemonic content retrieved at test (Griffiths et al., 2019; Karlsson et al., 2020; Martín-Buro et al., 2020). In the context of the current object-based memory paradigm, the finding that accurately remembered trials were associated with stronger alpha/beta power reductions could be interpreted as evidence that fine-grained perceptual details were more successfully encoded through deeper mnemonic processing, expressed at neural level as stronger alpha/beta desynchronization (Cohen & Kohn, 2011; Hanslmayr et al., 2012, 2016). However, this interpretation can also be viewed through the lens of the oculomotor system, particularly given the predictive role of saccade count in encoding quality and its close coupling with alpha/beta power reductions.

Accumulating evidence shows that eye movements can modulate neural dynamics (Popov et al., 2021, 2023), even when they seem only indirectly relevant to the task (Liu et al., 2023; Popov, 2026). This mechanistic coupling has been further substantiated by electrophysiological studies time-locked to individual saccades. For instance, saccade direction has been associated with transient lateralization of alpha activity (Belyusar et al., 2013; Liu et al., 2023), whereas saccade size has been shown to modulate EEG activity both before and after saccade onset (Gordon et al., 2024; Nikolaev et al., 2013) and to be closely linked to post-saccadic alpha/beta dynamics (Wu et al., 2025). Saccade-locked activity has also been shown to induce low frequency phase reset in both cortical visual regions (Bartlett et al., 2011; Ito et al., 2011; Pan et al., 2023) and the hippocampus (Hoffman et al., 2013; Jutras et al., 2013; Katz et al., 2020; Staudigl et al., 2017, 2022; Zubair et al., 2026), suggesting a mechanistic coupling through which oculomotor system actively organizes neural dynamics to supporting the learning of visual information. When memory for visual materials is task-relevant and later tested, saccade-related power modulations and phase alignment has been linked to subsequent memory performance (Kragel et al., 2020; Nikolaev et al., 2023, 2025; Staudigl et al., 2017, 2022), pointing to a functional coordination between oculomotor and memory systems during memory formation. Although these effects are not limited to the alpha range, they support the broader view that the oculomotor system can actively structure low-frequency neural dynamics to facilitate visual memory formation (Kragel & Voss, 2022; Leszczynski & Schroeder, 2019; Ryan et al., 2020). This provides a plausible framework for interpreting the present findings. More frequent eye movements reflect a greater accumulation of visual samples during encoding, thereby supporting more precise memory for perceptual details. At the same time, individual saccades are accompanied by transient changes in low-frequency neural activity. When multiple saccades occur within a trial, these saccade-related responses may accumulate over the encoding period and appear at the trial level as stronger low-frequency power reductions (see Wu et al., 2025). Importantly, however, this does not imply that alpha/beta power decreases necessarily reflect memory formation directly, as the link between low-frequency power decreases and memory performance is not obligatory (Popov, 2026; Wu et al., 2025). Rather, the alpha/beta desynchronization observed here may index oculomotor sampling dynamics during encoding, with more frequent sampling associated with higher encoding quality reflected in later memory performance.

More broadly, appreciating the role of oculomotor behavior has important implications for the interpretation of cognitive and neural processes. Eye movements have often been treated primarily as artifacts in electrophysiological recordings, because they can introduce noise and affect data quality. Accordingly, many visual-memory EEG studies present stimuli around central fixation or instruct participants to maintain fixation during task performance, thereby limiting overt eye movements during encoding or maintenance (Bae & Luck, 2018; Chen et al., 2022; Hamidi et al., 2009). However, this practice cannot fully eliminate oculomotor activity, as the eyes do not remain completely still even during attempted fixation (Hafed et al., 2015; Martinez-Conde et al., 2004; Wang et al., 2025), and fixational eye movements can continue to modulate neural activity (Dimigen et al., 2009; Hafed et al., 2015; Liu et al., 2023; Lowet et al., 2018; Martinez-Conde et al., 2009). The current findings further show that the coupling between visual exploration and alpha/beta power reductions generalizes to simple object images. Here, we used objects presented with standard size (10 × 10 dva), a stimulus format that is comparable to those commonly used in classic visual-memory paradigms (Brady et al., 2008; Durteste et al., 2023; Karlsson et al., 2020). We show a strong association between neural activity and the eye movements used to explore these objects. This finding suggests that exploratory behavior should be considered even when studying relatively simple visual stimuli, because differences in neural signatures separated by cognitive outcomes, such as memory or attention, may reflect differences in oculomotor behavior (Balestrieri et al., 2024; Cruz et al., 2025). From this perspective, the oculomotor system is not merely a source of noise or a peripheral effect of cognition, but an integral part of the cognitive process itself. Neural differences observed across behavioral outcomes may therefore emerge from differences in how information is sampled through eye movements (Popov, 2026; Wu et al., 2025).

In sum, the current study shows that eye movements contribute to the alpha/beta SME associated with encoding quality and that oculomotor–to-alpha/beta coupling generalizes to simple object images. These findings highlight oculomotor behavior as an integral component of visual memory formation and a critical factor in interpreting neural signatures of cognition.

## 4. Methods

### 4.1 Participants

Thirty-two participants (16 male, 16 female) volunteered for the current study. Participants’ age ranged from 21 to 32 years (M = 26, SD= 3.23). Participants were recruited via flyers posted on the LMU university campus and through social media. Twenty-nine participants (90.6%) were right-handed, and three were left-handed, as assessed using the Edinburgh Handedness Inventory. Twenty-one participants (65.6%) were right-eye dominant, and eleven were left-eye dominant. All participants had no history of psychiatric or neurological disorders. They were screened for color blindness and had normal vision or corrected-to-normal vision with contact lenses. Participants taking medication that could affect brain activity were excluded and were required to have no history of substance abuse, including drug or alcohol abuse. Additionally, participants were asked to not consume more than 2 units of alcohol within 24 hours prior to the experiment. Participants received either monetary compensation or course credit for participation. The study was approved by the Ethics Committee of the Department of Psychology at Ludwig–Maximilians-Universität München. All participants provided written consent before participation.

Two participants were excluded from the study due to not completing the experiment, resulting in a final sample size of N = 30. The sample size was estimated before data collection based on the effect found in a preliminary experiment (dz = 0.93; Wu et al., 2025). A power analysis using G*power (Faul et al., 2007) yielded a sample size of N = 24 (α = 0.05, power = 0.99) for matched-samples t-test. We increased the sample size to N = 30 to account for the potential overestimation of the effect size.

### 4.2 Stimuli

A pool of 864 images was compiled as stimuli, consisting of simple object images presented against a white background. Most of the stimuli were sourced from a publicly available image database (Brady et al., 2008), which has been widely used in previous studies to assess detailed memory representations (for a review, see Stark et al., 2019). The remaining stimuli were obtained from online sources. All stimuli were square-shaped and presented at a size of 10 degrees of visual angle (dva) by 10 dva. The full set of 864 images represented 432 unique objects, with each object having two perceptually similar, but not identical, paired images (see Fig.1A for example images). Of the 432 objects, 216 represented consumable items (‘edible’ category), and the other 216 represented non-consumable items (‘non-edible’ category). The timing of stimuli presentation was controlled by MATLAB using the Psychophysics Toolbox (Brainard, 1997).

To quantify the intrinsic properties of the images we used MemNet (Khosla et al., 2015). This is a pre-trained convolutional neural network (CNN) trained on 60,000 images to estimate a memorability score for each image used in the current study. MemNet captures image-level attributes related to memorability, including saliency, popularity, and aesthetics, and returns a continuous score ranging from 0 to 1, with higher values indicating a greater likelihood that an image will be remembered. The output scores allowed us to evaluate whether the two perceptually similar images within each object pair were comparable in intrinsic memorability, and to test whether intrinsic stimulus memorability could explain variability in saccade count and encoding quality.

### 4.3 Design and Procedure

The experiment began after participants provided written informed consent. EEG setup was performed while participants read the task instructions. Once the setup was complete, each participant was guided into a sound-attenuated room where the experiment took place. After being seated and adjusting their position to rest their chin comfortably on a chin rest, we conducted the calibration and validation of the eye tracker. The experiment started after calibration.

Participants first completed a brief practice session consisting of three trials to familiarize themselves with the procedure and keypress responses. The main experiment began after the practice session. The practice stimuli were not used in the main task.

The experiment (Fig. 1B) consisted of two parts: a study phase and a test phase.

#### Study phase

The study phase consisted of 6 blocks, each divided into 3 parts, with 16 images presented per part. Participants were instructed to take self-paced breaks between parts and blocks. In total, the participants viewed 288 images. For each participant, images were randomly selected from the stimulus pool, with each part consisting of 50% ‘edible’ and 50% ‘non-edible’ objects. Only one image from each object pair was presented at study phase.

Each trial started with a white central fixation cross (size: 1 x 1 dva; duration: 1.5 ± 0.2 Sec jitter), followed by a centrally displayed object image (size: 10 x 10 dva; duration: 2.5 Sec). Then, a response screen was displayed that prompted participants to report whether the displayed object is edible or non-edible by pressing one of two corresponding keys on the keyboard. The next trial began after a self-paced response. Once the study phase was completed (after approximately 30 minutes), participants took a 10-minute break. During this time, the participants completed the Edinburgh Handedness Inventory and the eye dominance test. Following the break, participants completed a short practice session for the test phase (4 trials) to become familiar with the procedure and key assignments.

#### Test phase

In the test phase, participants viewed a total of 432 images, divided into 15 blocks. A trial in the test phase started with a white central fixation cross (size: 1 dva; duration: 1.5 ± 0.2 Sec jitter), followed by a centrally displayed object image (size: 10 x 10 dva; duration: 2.5 Sec).

Participants were instructed to indicate whether the presented image corresponded to an exact repetition of an image presented during the study phase (Target), a perceptually similar but not identical image of an object presented during the study phase (Lure), or an object that has not been presented before (New). After providing the recognition judgment, participants were asked to indicate the confidence level for the judgment on a scale from 1 to 4, where 1 stands for ‘very unsure’ and 4 stands for ‘very sure’. The recognition judgment and the confidence rating were self-paced. Thereafter, the next trial started.

One-third of the 432 images (144 images) were Targets (exact repetitions), one-third were Lures (perceptually similar but not identical to previously seen images), and one-third were New (novel images not presented during the study phase). Additionally, half of each category consisted of images of ‘edible’ objects, with the remaining half corresponding to ‘non-edible’ objects. The test phase lasted approximately 1 hour.

### 4.4 Data acquisition

#### Gaze data acquisition

Binocular gaze positions were recorded throughout the experiment using the EyeLink 1000 Plus system (SR Research) at a sampling rate of 1000 Hz.

#### EEG data acquisition

The EEG was recorded using the EEGo system by ANT Neuro. The setup consisted of 64 Ag/AgCl electrodes arranged according to the international 10–20 system, with electrode AFz used as the ground and CPz as the online reference. A 64-channel EEG cap (Waveguard™ Original) was used. Electrode impedance was maintained at or below 10 kΩ at the start of the experiment. EEG signals were sampled at a rate of 1000 Hz. Additionally, horizontal and vertical electrooculogram (EOG) were simultaneously recorded.

### 4.5 Analyses

#### 4.5.1 Behavioral data analysis

Memory for the encoded images was assessed at the test phase. Encoding quality was categorized into three levels based on participant’s recognition responses: Accurately remembered (AR) trials were those in which participants correctly identified whether the test image was an exact repetition (Target) or a perceptually similar but not identical image (Lure) of an object shown during encoding. Non-accurately remembered (NR) trials were those in which participants misclassified the test image: responding Target when a Lure was shown, or Lure when a Target was presented. Forgotten (F) trials were those where participants responded New to either a previously presented Target or the corresponding Lure image.

#### 4.5.2 EEG Analysis

EEG data were preprocessed offline using MATLAB with the open-source FieldTrip toolbox (Oostenveld et al., 2011) and custom-written code. The continuous EEG signal was segmented into epochs time-locked to image onset, with each epoch spanning from 2.3 Sec before to 3.5 Sec after stimulus presentation. A notch filter was applied to suppress line noise at the electrical frequency of 50 Hz. The data were then demeaned and detrended. Following this, a visual inspection was conducted to identify and remove trials and channels exhibiting excessive variance. The remaining data were re-referenced to the average of all scalp electrodes. Independent Component Analysis (ICA) was performed using the Runica algorithm (Delorme & Makeig, 2004) to identify and remove components associated with oculo-muscular and cardiac artifacts. Channels identified as bad during preprocessing were interpolated based on the average of all neighboring electrodes. A final visual inspection was conducted at the trial level to manually reject any remaining trials contaminated by artifacts.

TFRs were computed using a sliding window of 0.5 Sec and a Hanning taper. A frequency resolution of 2 Hz was applied, covering the range from 2 to 40 Hz. Power estimates were averaged across trials for each condition (e.g., remembered vs. forgotten) and baseline-corrected to the time window from –1 to –0.25 Sec relative to stimulus onset.

Source reconstruction of the scalp EEG was performed using the Dynamic Imaging of Coherent Sources (DICS) beamforming technique (Gross et al., 2001). A cross-spectral density matrix was computed for the frequency band of interest (e.g., 10–28 Hz). Based on this matrix, spatial filters were generated for each voxel (1 cm³ resolution) to estimate source power at specific brain locations.

These filters were computed combing the data from both pre- (e.g., –1 to –0.25 Sec) and post-stimulus intervals (e.g., 0.5 to 2.5 Sec) following the common filter approach. For each participant, a standardized head model was generated using standard MRI template provided by FieldTrip. Data analysis was performed in the same way as on the scalp.

#### 4.5.3 Eye Data Analyses

Raw binocular gaze data were converted offline into units of dva relative to the center of the screen. Gaze data were segmented into epochs covering –1.3 Sec before to 2.5 Sec after the stimulus onset. Blinks were identified by detecting clusters of missing data in the time series.

For saccade detection, we calculated the two-dimensional (2-D) velocity of eye movements using the horizontal and vertical gaze positions. Chunks of samples exceeding 4 times the trial-based median velocity and lasting longer than 12 milliseconds were marked as saccades (Engbert & Kliegl, 2003). To increase saccades detection precision, saccades occurring within 100 milliseconds before or after a blink were automatically removed. Remaining false positives (e.g., abrupt gaze shifts due to noise) were excluded following manual trial-by-trial inspection. Final saccades were defined as either (i) binocular saccades, which were detected in both eyes within overlapping time windows, merged by taking the earliest onset and latest offset across eyes, or (ii) monocular saccades, which were detected in only one eye when no corresponding event was identified in the other eye (e.g., due to missing or noisy data). To avoid double-counting, a minimum inter-saccadic interval of 50 milliseconds was applied: any potential subsequent saccades within this window were discarded. Additionally, trials with more than 50% missing samples in both eyes were excluded from further analysis (8.62% of trials per participant on average, SD = 3.91%). Binocular saccades were merged by averaging their gaze position in both eyes. When saccades were detected in only one eye, they were directly extracted. Saccade amplitudes were calculated as the Euclidean distance between gaze positions at saccade onset and offset.

To quantify gaze variability during the 2.5 Sec image viewing, we calculated a gaze density matrix for each trial. We used gaze data from the eye with fewer rejected trials following preprocessing; if the number of rejected trials was equal for both eyes, data from the dominant eye were used. To eliminate residual blink artifacts, data within 100 milliseconds before and after detected blinks were replaced with NaNs. Horizontal and vertical gaze positions were binned into a 2D array. The bin counts in each 2-D bin were normalized to the total counts of gaze positions and then smoothed using a 2-D Gaussian filter (with width parameter sigma set to 2.5, following the procedure described by Popov & Staudigl (2023)). Gaze density matrices were then averaged across trials for each condition for subsequent statistical testing.

#### 4.5.4 Statistical analysis

To statistically evaluate differences in neural activity as well as gaze variability between conditions, non-parametric cluster permutation tests with Monte Carlo randomization were employed to identify clusters across time point, frequencies and electrodes (whenever applicable). The Monte Carlo randomization process generated a null distribution. A dependent samples t-test was used when two conditions were tested. A cluster correction was applied to group adjacent data points that exceeded the significance threshold into clusters. The sum of t-values within each cluster was computed and then compared against the null distribution. Clusters were deemed significant if they exceeded an alpha threshold of 0.05. When more than two conditions were tested (e.g., accurately remembered vs. non-accurately remembered vs. forgotten), an *F*-test was conducted to identify clusters. Similarly, the cluster correction and significance were assessed through Monte Carlo permutation. Clusters were considered significant if they surpassed an alpha threshold of 0.05.

To address the imbalance of numbers of trials when comparing two conditions, a trial-balancing procedure was applied. Specifically, for each participant, trials from the condition with more trials were randomly subsampled to match the number in the other condition. This was repeated 100 times, and the resulting TFRs or gaze density arrays were averaged across iterations prior to statistical testing.

To assess the joint contribution of encoding quality and eye movements to the identified alpha/beta SME, we implemented a linear mixed-effects model (LMM) on posterior alpha/beta power across time. In this model, the dependent variable was power averaged across the 8–24 Hz frequency range, covering the frequency range of the detected alpha/beta SME, at each time point relative to the baseline period. Power values were averaged across 19 posterior electrodes: Pz, P1/P2, P3/P4, P5/P6, P7/P8, POz, PO3/PO4, PO5/PO6, PO7/PO8, Oz, O1/O2, in line with previous studies consistently reporting alpha/beta SMEs over posterior regions (Griffiths et al., 2021; Hanslmayr et al., 2009; Karlsson et al., 2020). Fixed effects included encoding quality, coded as 0 for F, 1 NR, and 2 for AR trials, the number of saccades per trial, and their interaction. Subject was included as a grouping variable, with random intercepts and slopes for each fixed effect. Statistical significance was assessed using false discovery rate (FDR) correction applied to each fixed-effect term, with a significance threshold of α = 0.05. A control analysis following the same procedure was applied to 17 anterior electrodes: Fpz, Fp1/2, AFz, AF3/4, AF7/8, Fz, F1/2, F3/4, F5/6, F7/8.

To evaluate to what extend encoding quality was associated with the intrinsic properties of the images and eye movements, we fitted an LMM with encoding quality (coded as 0 for F, 1 NR, and 2 for AR trials) as dependent variable. The z-transformed memorability score and saccade count per trial were included as fixed effects and random intercepts were specified for both subject and image. In addition, we fitted two reduced models with either memorability score or saccade counts as the sole predictor. In these models, the z-transformed memorability score or saccade count value was included as a fixed effect, and subject and image was again included as a random intercept. Finally, to evaluate whether the number of saccades made during viewing could be predicted by intrinsic image properties, we fitted an LMM with z-transformed saccade count as the dependent variable and z-transformed image memorability score as a fixed effect. Random intercepts were included for both subject and image.

## Acknowledgments

This work was supported by the Deutsche Forschungsgemeinschaft (DFG, German Research Foundation) – Project number 553351953 (awarded to X. Wu). We thank all participants who volunteered to participate in this study.

## Author Contributions

L.G.: methodology, formal analysis, investigation, interpretation of results, data curation, writing — original draft, writing — review and editing, visualization. T.S.: conceptualization, methodology, investigation, interpretation of results, data curation, writing — review and editing, supervision. X.W.: conceptualization, methodology, formal analysis, investigation, interpretation of results, data curation, writing — original draft, writing — review and editing, visualization, supervision, project administration and funding acquisition.

## Data availability

Data will be uploaded to a publicly available repository upon publication.

## Code availability

All code related to the analyses of the manuscript will be made publicly available upon publication.

## References

1. Amer, T., Wynn, J. S., Porterfield, M. M., Schacter, D. L., & Davachi, L. (2026). Gaze patterns reveal attention-based modulation of lure discrimination. Cognition, 274, 106553. 10.1016/j.cognition.2026.106553

2. Bae, G.-Y., & Luck, S. J. (2018). Dissociable Decoding of Spatial Attention and Working Memory from EEG Oscillations and Sustained Potentials. The Journal of Neuroscience: The Official Journal of the Society for Neuroscience, 38(2), 409–422. 10.1523/JNEUROSCI.2860-17.2017

3. Balestrieri, E., Michel, R., & Busch, N. A. (2024). Alpha-Band Lateralization and Microsaccades Elicited by Exogenous Cues Do Not Track Attentional Orienting. ENeuro, 11(2). 10.1523/ENEURO.0076-23.2023

4. Bartlett, A. M., Ovaysikia, S., Logothetis, N. K., & Hoffman, K. L. (2011). Saccades during Object Viewing Modulate Oscillatory Phase in the Superior Temporal Sulcus. Journal of Neuroscience, 31(50), 18423–18432. 10.1523/JNEUROSCI.4102-11.2011

5. Belyusar, D., Snyder, A. C., Frey, H.-P., Harwood, M. R., Wallman, J., & Foxe, J. J. (2013). Oscillatory alpha-band suppression mechanisms during the rapid attentional shifts required to perform an anti-saccade task. NeuroImage, 65, 395–407. 10.1016/j.neuroimage.2012.09.061

6. Brady, T. F., Konkle, T., Alvarez, G. A., & Oliva, A. (2008). Visual long-term memory has a massive storage capacity for object details. Proceedings of the National Academy of Sciences, 105(38), 14325–14329. 10.1073/pnas.0803390105

7. Brainard D. H. (1997). The Psychophysics Toolbox. 10.1163/156856897X00357

8. Broers, N., Bainbridge, W. A., Michel, R., Balestrieri, E., & Busch, N. A. (2022). The extent and specificity of visual exploration determines the formation of recollected memories in complex scenes. Journal of Vision, 22(11), 9. 10.1167/jov.22.11.9

9. Chen, Y.-T., Ede, F. van, & Kuo, B.-C. (2022). Alpha Oscillations Track Content-Specific Working Memory Capacity. Journal of Neuroscience, 42(38), 7285–7293. 10.1523/JNEUROSCI.2296-21.2022

10. Cohen, M. R., & Kohn, A. (2011). Measuring and interpreting neuronal correlations. Nature Neuroscience, 14(7), 811–819. 10.1038/nn.2842

11. Cruz, G., Melcón, M., Sutandi, L., Palva, J. M., Palva, S., & Thut, G. (2025). Oscillatory Brain Activity in the Canonical Alpha-Band Conceals Distinct Mechanisms in Attention. Journal of Neuroscience, 45(1). 10.1523/JNEUROSCI.0918-24.2024

12. Delorme, A., & Makeig, S. (2004). EEGLAB: An open source toolbox for analysis of single-trial EEG dynamics including independent component analysis. Journal of Neuroscience Methods, 134(1), 9–21. 10.1016/j.jneumeth.2003.10.009

13. Dimigen, O., Valsecchi, M., Sommer, W., & Kliegl, R. (2009). Human Microsaccade-Related Visual Brain Responses. Journal of Neuroscience, 29(39), 12321–12331. 10.1523/JNEUROSCI.0911-09.2009

14. Durteste, M., Van Poucke, L., Combariza, S., Benziane, B., Sahel, J.-A., Ramanoël, S., & Arleo, A. (2023). The vertical position of visual information conditions spatial memory performance in healthy aging. Communications Psychology, 1(1), 2. 10.1038/s44271-023-00002-3

15. Engbert, R., & Kliegl, R. (2003). Microsaccades uncover the orientation of covert attention. Vision Research, 43(9), 1035–1045. 10.1016/s0042-6989(03)00084-1

16. Faul, F., Erdfelder, E., Lang, A.-G., & Buchner, A. (2007). G*Power 3: A flexible statistical power analysis program for the social, behavioral, and biomedical sciences. Behavior Research Methods, 39(2), 175–191. 10.3758/BF03193146

17. Fehlmann, B., Coynel, D., Schicktanz, N., Milnik, A., Gschwind, L., Hofmann, P., Papassotiropoulos, A., & de Quervain, D. J.-F. (2020). Visual Exploration at Higher Fixation Frequency Increases Subsequent Memory Recall. Cerebral Cortex Communications, 1(1), tgaa032. 10.1093/texcom/tgaa032

18. Fellner, M.-C., Bäuml, K.-H. T., & Hanslmayr, S. (2013). Brain oscillatory subsequent memory effects differ in power and long-range synchronization between semantic and survival processing. NeuroImage, 79, 361–370. 10.1016/j.neuroimage.2013.04.121

19. Gordon, S. M., Dalangin, B., & Touryan, J. (2024). Saccade size predicts onset time of object processing during visual search of an open world virtual environment. NeuroImage, 298, 120781. 10.1016/j.neuroimage.2024.120781

20. Griffiths, B. J., Martín-Buro, M. C., Staresina, B. P., & Hanslmayr, S. (2021). Disentangling neocortical alpha/beta and hippocampal theta/gamma oscillations in human episodic memory formation. NeuroImage, 242, 118454. 10.1016/j.neuroimage.2021.118454

21. Griffiths, B. J., Mayhew, S. D., Mullinger, K. J., Jorge, J., Charest, I., Wimber, M., & Hanslmayr, S. (2019). Alpha/beta power decreases track the fidelity of stimulus-specific information. ELife, 8, e49562. 10.7554/eLife.49562

22. Gross, J., Kujala, J., Hämäläinen, M., Timmermann, L., Schnitzler, A., & Salmelin, R. (2001). Dynamic imaging of coherent sources: Studying neural interactions in the human brain. Proceedings of the National Academy of Sciences, 98(2), 694–699. 10.1073/pnas.98.2.694

23. Hafed, Z. M., Chen, C.-Y., & Tian, X. (2015). Vision, Perception, and Attention through the Lens of Microsaccades: Mechanisms and Implications. Frontiers in Systems Neuroscience, 9. 10.3389/fnsys.2015.00167

24. Hamidi, M., Slagter, H. A., Tononi, G., & Postle, B. R. (2009). Repetitive transcranial magnetic stimulation affects behavior by biasing endogenous cortical oscillations. Frontiers in Integrative Neuroscience, 3. 10.3389/neuro.07.014.2009

25. Hanslmayr, S., Spitzer, B., & Bäuml, K.-H. (2009). Brain Oscillations Dissociate between Semantic and Nonsemantic Encoding of Episodic Memories. Cerebral Cortex, 19(7), 1631–1640. 10.1093/cercor/bhn197

26. Hanslmayr, S., Staresina, B. P., & Bowman, H. (2016). Oscillations and Episodic Memory: Addressing the Synchronization/Desynchronization Conundrum. Trends in Neurosciences, 39(1), 16–25. 10.1016/j.tins.2015.11.004

27. Hanslmayr, S., Staudigl, T., & Fellner, M.-C. (2012). Oscillatory power decreases and long-term memory: The information via desynchronization hypothesis. Frontiers in Human Neuroscience, 6. https://www.frontiersin.org/articles/10.3389/fnhum.2012.00074

28. Henderson, J. M., & Hollingworth, A. (1999). High-level scene perception. Annual Review of Psychology, 50, 243–271. 10.1146/annurev.psych.50.1.243

29. Henderson, J. M., Williams, C. C., & Falk, R. J. (2005). Eye movements are functional during face learning. Memory & Cognition, 33(1), 98–106. 10.3758/BF03195300

30. Hoffman, K. L., Dragan, M. C., Leonard, T. K., Micheli, C., Montefusco-Siegmund, R., & Valiante, T. A. (2013). Saccades during visual exploration align hippocampal 3–8 Hz rhythms in human and non-human primates. Frontiers in Systems Neuroscience, 7. 10.3389/fnsys.2013.00043

31. Ito, J., Maldonado, P., Singer, W., & Grün, S. (2011). Saccade-related modulations of neuronal excitability support synchrony of visually elicited spikes. Cerebral Cortex (New York, N.Y.: 1991), 21(11), 2482–2497. 10.1093/cercor/bhr020

32. Jensen, O., & Mazaheri, A. (2010). Shaping Functional Architecture by Oscillatory Alpha Activity: Gating by Inhibition. Frontiers in Human Neuroscience, 4. 10.3389/fnhum.2010.00186

33. Johansson, R., Nyström, M., Dewhurst, R., & Johansson, M. (2022). Eye-movement replay supports episodic remembering. Proceedings of the Royal Society B: Biological Sciences, 289(1977), 20220964. 10.1098/rspb.2022.0964

34. Jutras, M. J., Fries, P., & Buffalo, E. A. (2013). Oscillatory activity in the monkey hippocampus during visual exploration and memory formation. Proceedings of the National Academy of Sciences, 110(32), 13144–13149. 10.1073/pnas.1302351110

35. Kafkas, A., & Montaldi, D. (2011). Recognition Memory Strength is Predicted by Pupillary Responses at Encoding While Fixation Patterns Distinguish Recollection from Familiarity. Quarterly Journal of Experimental Psychology, 64(10), 1971–1989. 10.1080/17470218.2011.588335

36. Karlsson, A. E., & Sander, M. C. (2023). Altered alpha/beta desynchronization during item–context binding contributes to the associative deficit in older age. Cerebral Cortex, 33(6), 2455–2469. 10.1093/cercor/bhac219

37. Karlsson, A. E., Wehrspaun, C. C., & Sander, M. C. (2020). Item recognition and lure discrimination in younger and older adults are supported by alpha/beta desynchronization. Neuropsychologia, 148, 107658. 10.1016/j.neuropsychologia.2020.107658

38. Katz, C. N., Patel, K., Talakoub, O., Groppe, D., Hoffman, K., & Valiante, T. A. (2020). Differential Generation of Saccade, Fixation, and Image-Onset Event-Related Potentials in the Human Mesial Temporal Lobe. Cerebral Cortex, 30(10), 5502–5516. 10.1093/cercor/bhaa132

39. Khosla, A., Raju, A. S., Torralba, A., & Oliva, A. (2015). Understanding and Predicting Image Memorability at a Large Scale. Proceedings of the 2015 IEEE International Conference on Computer Vision (ICCV), ICCV’15, 2390–2398. 10.1109/ICCV.2015.275

40. Kirwan, C. B., & Stark, C. E. L. (2007). Overcoming interference: An fMRI investigation of pattern separation in the medial temporal lobe. Learning & Memory, 14(9), 625–633. 10.1101/lm.663507

41. Klimesch, W. (2012). Alpha-band oscillations, attention, and controlled access to stored information. Trends in Cognitive Sciences, 16(12), 606–617. 10.1016/j.tics.2012.10.007

42. Kragel, J. E., VanHaerents, S., Templer, J. W., Schuele, S., Rosenow, J. M., Nilakantan, A. S., & Bridge, D. J. (2020). Hippocampal theta coordinates memory processing during visual exploration. ELife, 9, e52108. 10.7554/eLife.52108

43. Kragel, J. E., & Voss, J. L. (2022). Looking for the neural basis of memory. Trends in Cognitive Sciences, 26(1), 53–65. 10.1016/j.tics.2021.10.010

44. Leszczynski, M., & Schroeder, C. E. (2019). The Role of Neuronal Oscillations in Visual Active Sensing. Frontiers in Integrative Neuroscience, 13. 10.3389/fnint.2019.00032

45. Liu, B., Nobre, A. C., & van Ede, F. (2023). Microsaccades transiently lateralise EEG alpha activity. Progress in Neurobiology, 224, 102433. 10.1016/j.pneurobio.2023.102433

46. Loftus, G. R. (1972). Eye fixations and recognition memory for pictures. Cognitive Psychology, 3(4), 525–551. 10.1016/0010-0285(72)90021-7

47. Long, N. M., Burke, J. F., & Kahana, M. J. (2014). Subsequent memory effect in intracranial and scalp EEG. NeuroImage, 84, 488–494. 10.1016/j.neuroimage.2013.08.052

48. Lowet, E., Gomes, B., Srinivasan, K., Zhou, H., Schafer, R. J., & Desimone, R. (2018). Enhanced Neural Processing by Covert Attention only during Microsaccades Directed toward the Attended Stimulus. Neuron, 99(1), 207–214.e3. 10.1016/j.neuron.2018.05.041

49. Martín-Buro, M. C., Wimber, M., Henson, R. N., & Staresina, B. P. (2020). Alpha Rhythms Reveal When and Where Item and Associative Memories Are Retrieved. Journal of Neuroscience, 40(12), 2510–2518. 10.1523/JNEUROSCI.1982-19.2020

50. Martinez-Conde, S., Macknik, S. L., & Hubel, D. H. (2004). The role of fixational eye movements in visual perception. Nature Reviews Neuroscience, 5(3), 229–240. 10.1038/nrn1348

51. Martinez-Conde, S., Macknik, S. L., Troncoso, X. G., & Hubel, D. H. (2009). Microsaccades: A neurophysiological analysis. Trends in Neurosciences, 32(9), 463–475. 10.1016/j.tins.2009.05.006

52. Molitor, R. J., Ko, P. C., Hussey, E. P., & Ally, B. A. (2014). Memory-related eye movements challenge behavioral measures of pattern completion and pattern separation. Hippocampus, 24(6), 666–672. 10.1002/hipo.22256

53. Nikolaev, A. R., Bramão, I., Johansson, R., & Johansson, M. (2023). Episodic memory formation in unrestricted viewing. NeuroImage, 266, 119821. 10.1016/j.neuroimage.2022.119821

54. Nikolaev, A. R., Johansson, R., Bramão, I., & Johansson, M. (2025). Neural Dynamics of Relational Memory Retrieval Across Eye Movements. Psychophysiology, 62(11), e70185. 10.1111/psyp.70185

55. Nikolaev, A. R., Jurica, P., Nakatani, C., Plomp, G., & van Leeuwen, C. (2013). Visual encoding and fixation target selection in free viewing: Presaccadic brain potentials. Frontiers in Systems Neuroscience, 7. 10.3389/fnsys.2013.00026

56. Noh, E., Herzmann, G., Curran, T., & de Sa, V. R. (2014). Using single-trial EEG to predict and analyze subsequent memory. NeuroImage, 84, 712–723. 10.1016/j.neuroimage.2013.09.028

57. Olsen, R. K., Sebanayagam, V., Lee, Y., Moscovitch, M., Grady, C. L., Rosenbaum, R. S., & Ryan, J. D. (2016). The relationship between eye movements and subsequent recognition: Evidence from individual differences and amnesia. Cortex, 85, 182–193. 10.1016/j.cortex.2016.10.007

58. Oostenveld, R., Fries, P., Maris, E., & Schoffelen, J.-. M. (2011). FieldTrip: Open source software for advanced analysis of MEG, EEG, and invasive electrophysiological data. Comput. Intell. Neurosci., 2011. 10.1155/2011/156869

59. Paller, K. A., & Wagner, A. D. (2002). Observing the transformation of experience into memory. Trends in Cognitive Sciences, 6(2), 93–102. 10.1016/S1364-6613(00)01845-3

60. Pan, Y., Popov, T., Frisson, S., & Jensen, O. (2023). Saccades are locked to the phase of alpha oscillations during natural reading. PLOS Biology, 21(1), e3001968. 10.1371/journal.pbio.3001968

61. Pertzov, Y., Avidan, G., & Zohary, E. (2009). Accumulation of visual information across multiple fixations. Journal of Vision, 9(10), 2. 10.1167/9.10.2

62. Popov, T. (2026). Misinterpreting Electrophysiology in Human Cognitive Neuroscience. Psychophysiology, 63(4), e70303. 10.1111/psyp.70303

63. Popov, T., Gips, B., Weisz, N., & Jensen, O. (2023). Brain areas associated with visual spatial attention display topographic organization during auditory spatial attention. Cerebral Cortex, 33(7), 3478–3489. 10.1093/cercor/bhac285

64. Popov, T., Miller, G. A., Rockstroh, B., Jensen, O., & Langer, N. (2021). Alpha oscillations link action to cognition: An oculomotor account of the brain’s dominant rhythm (p. 2021.09.24.461634). bioRxiv. 10.1101/2021.09.24.461634

65. Popov, T., & Staudigl, T. (2023). Cortico-ocular coupling in the service of episodic memory formation. Progress in Neurobiology, 227, 102476. 10.1016/j.pneurobio.2023.102476

66. Ryan, J. D., & Shen, K. (2020). The eyes are a window into memory. *Current Opinion in Behavioral Sciences*, Understanding Memory: Which Level of Analysis*?*, 32, 1–6. 10.1016/j.cobeha.2019.12.014

67. Ryan, J. D., Shen, K., & Liu, Z.-X. (2020). The intersection between the oculomotor and hippocampal memory systems: Empirical developments and clinical implications. Annals of the New York Academy of Sciences, 1464(1), 115–141. 10.1111/nyas.14256

68. Sander, M. C., Fandakova, Y., Grandy, T. H., Shing, Y. L., & Werkle-Bergner, M. (2020). Oscillatory Mechanisms of Successful Memory Formation in Younger and Older Adults Are Related to Structural Integrity. Cerebral Cortex, 30(6), 3744–3758. 10.1093/cercor/bhz339

69. Sereno, S. C., & Rayner, K. (2003). Measuring word recognition in reading: Eye movements and event-related potentials. Trends in Cognitive Sciences, 7(11), 489–493. 10.1016/j.tics.2003.09.010

70. Stark, S. M., Kirwan, C. B., & Stark, C. E. L. (2019). Mnemonic Similarity Task: A Tool for Assessing Hippocampal Integrity. Trends in Cognitive Sciences, 23(11), 938–951. 10.1016/j.tics.2019.08.003

71. Stark, S. M., Yassa, M. A., Lacy, J. W., & Stark, C. E. L. (2013). A task to assess behavioral pattern separation (BPS) in humans: Data from healthy aging and mild cognitive impairment. *Neuropsychologia*, Special Issue on Functional Neuroimaging of Episodic Memory, 51(12), 2442–2449. 10.1016/j.neuropsychologia.2012.12.014

72. Staudigl, T., Hartl, E., Noachtar, S., Doeller, C. F., & Jensen, O. (2017). Saccades are phase-locked to alpha oscillations in the occipital and medial temporal lobe during successful memory encoding. PLoS Biology, 15(12), e2003404. 10.1371/journal.pbio.2003404

73. Staudigl, T., Minxha, J., Mamelak, A. N., Gothard, K. M., & Rutishauser, U. (2022). Saccade-related neural communication in the human medial temporal lobe is modulated by the social relevance of stimuli. Science Advances, 8(11), eabl6037. 10.1126/sciadv.abl6037

74. Voss, J. L., Bridge, D. J., Cohen, N. J., & Walker, J. A. (2017). A Closer Look at the Hippocampus and Memory. Trends in Cognitive Sciences, 21(8), 577–588. 10.1016/j.tics.2017.05.008

75. Wagner, A. D., Koutstaal, W., & Schacter, D. L. (1999). When encodong yields remembering: Insights from event-related neuroimaging. Philosophical Transactions of the Royal Society B: Biological Sciences, 354(1387), 1307–1324. 10.1098/rstb.1999.0481

76. Wang, J. Z., Cherici, C., & Rucci, M. (2025). Spatial and Temporal Factors Influencing Fixational Saccades. Journal of Neuroscience, 45(39). 10.1523/JNEUROSCI.2175-24.2025

77. Wu, X., Popov, T., Beilner, T., Fearns, N., Vollmar, C., Kaufmann, E., Remi, J., & Staudigl, T. (2025). Alpha/Beta oscillations reflect the dynamics of the oculomotor system: A new perspective on subsequent memory effects (p. 2025.07.29.667451). bioRxiv. 10.1101/2025.07.29.667451

78. Wynn, J. S., Shen, K., & Ryan, J. D. (2019). Eye Movements Actively Reinstate Spatiotemporal Mnemonic Content. Vision, 3(2), 21. 10.3390/vision3020021

79. Yassa, M. A., & Stark, C. E. L. (2011). Pattern separation in the hippocampus. Trends in Neurosciences, 34(10), 515–525. 10.1016/j.tins.2011.06.006

80. Zubair, H. N., Stangl, M., Topalovic, U., Inman, C., Seeber, M., Hiller, S., Rao, V. R., Halpern, C. H., Eliashiv, D., Fried, I., & Suthana, N. (2026). Eye movements reflect memory-related theta activity in the human brain. PLOS Biology, 24(3), e3003695. 10.1371/journal.pbio.3003695

