## Supplementary Material for "Eye movements predict object encoding quality and link it to alpha/beta oscillations"


#### Abbreviated title

Eye movements link encoding to alpha/beta activity


**Corresponding authors’ email addresses:**

xiongbo.wu@psy.lmu.de & tobias.staudigl@psy.lmu.de

### Supplementary Material

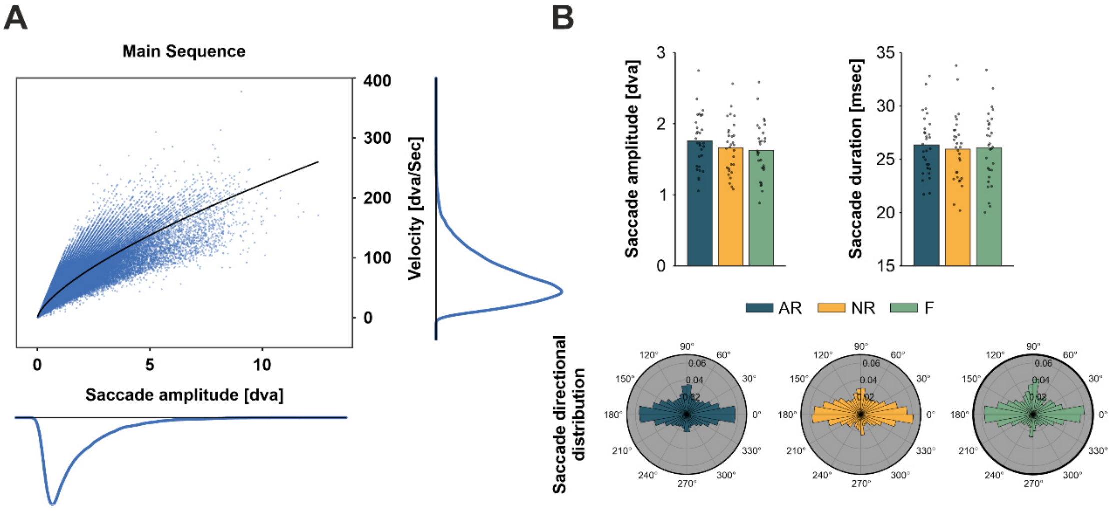


**Supplementary Figure 1**. **Saccade parameters.** (**A**) The amplitude and velocity of all detected saccades across participants are shown, with the distribution of velocity and amplitude depicted by the blue line. The average saccade amplitude and velocity were (M = 1.77 dva, SD = 1.47; M = 64.83 dva/Sec, SD = 38.31) respectively. The saccade main sequence is shown by the black curve, fitted to log-transformed saccade amplitude and velocity values. Saccade velocity increased proportionally with saccade amplitude. (**B**) Subject-averaged saccade amplitude (top left) and duration (top right) separated by encoding quality. Trials with higher encoding quality were accompanied by larger saccades (linear contrast: $F_{(1, 29)} = 24.52$, $p < 0.001$; quadratic contrast: $F_{(1, 29)} = 1.76$, $p = 0.194$), but no significant difference in saccade duration (linear contrast: $F_{(1, 29)} = 1.29$, $p = 0.265$; quadratic contrast: $F_{(1, 29)} = 2.85$, $p = 0.102$). Subject-averaged saccade direction distributions are shown on the bottom.

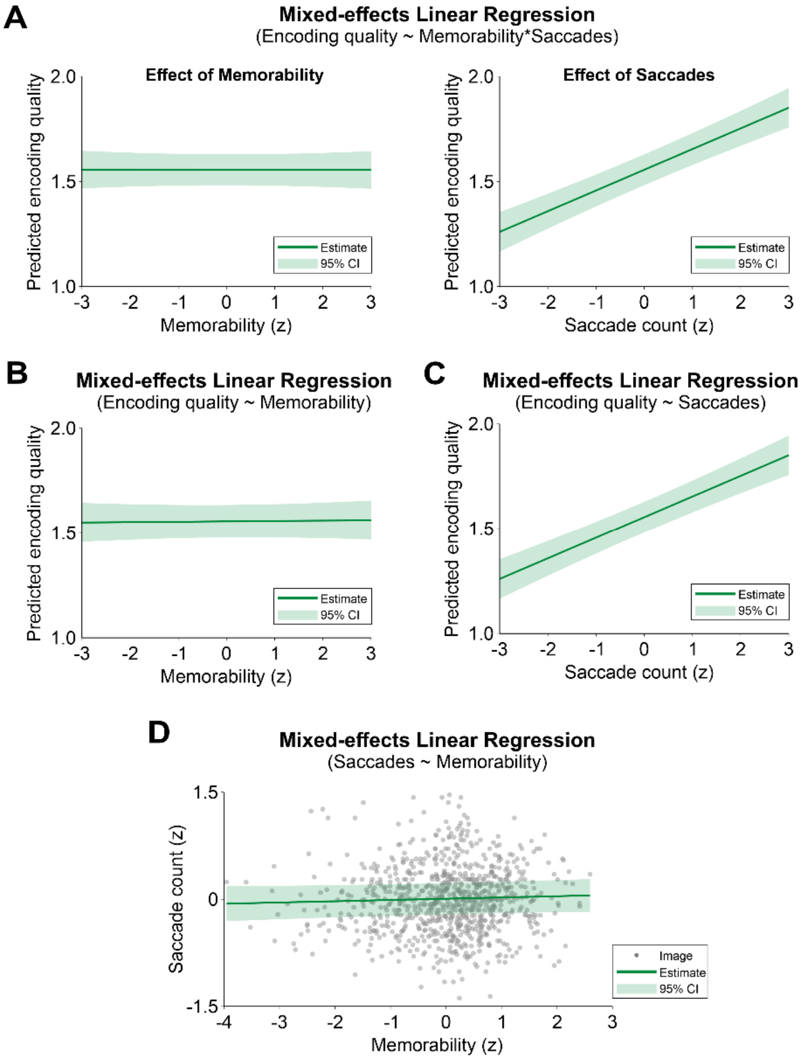


**Supplementary Figure 2**. **Eye movements, but not image intrinsic properties, reflect encoding quality.** (**A**) Linear mixed-effects model (LMM) predicting encoding quality from intrinsic image memorability and saccade count. Image memorability was not a significant predictor of encoding quality ($\beta = -0.0003$, $t_{(7520)} = -0.04$, $p = 0.971$), whereas saccade count was a significant positive predictor ($\beta = 0.0985$, $t_{(7520)} = 9.92$, $p < 0.001$). The interaction between image memorability and saccade count was not significant ($\beta = -0.0067$, $t_{(7520)} = -0.84$, $p = 0.399$). (**B**) LMM predicting encoding quality with image memorability as the sole predictor. Image memorability did not significantly predict encoding quality ($\beta = 0.0018$, $t_{(7522)} = 0.21$, $p = 0.834$). (**C**) LMM predicting encoding quality with saccade count as the sole predictor. Saccade count significantly and positively predicted encoding quality ($\beta = 0.0985$, $t_{(7522)} = 9.92$, $p < 0.001$). (**D**) LMM predicting saccade count from image memorability. Image memorability did not significantly predict saccade count during viewing ($\beta = 0.0177$, $t_{(7522)} = 1.25$, $p = 0.212$).

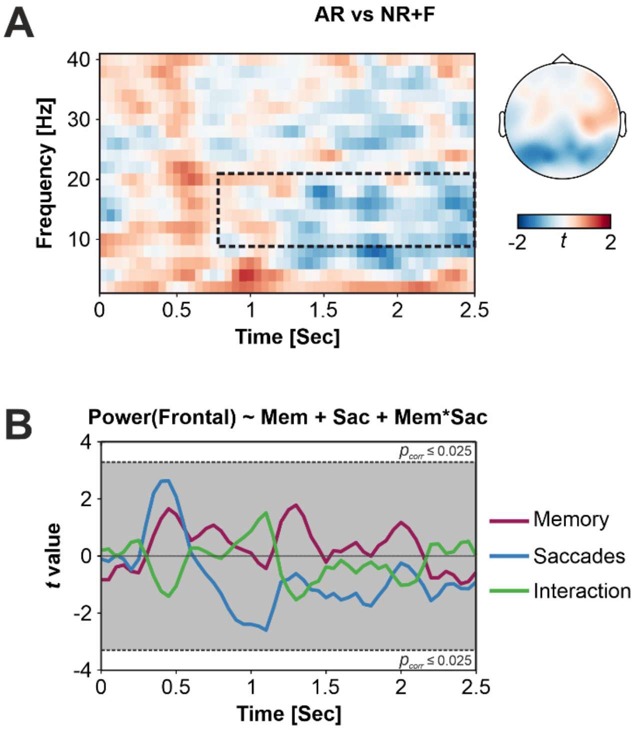


**Supplementary Figure 3**. (**A**) Whole-scalp time-frequency representation of the alpha/beta subsequent memory contrast. Time-frequency representations were contrasted between accurately remembered trials (AR) and not accurately remembered/forgotten trials (NR + F), without applying an electrode mask. The rectangle dash line indicates the time-frequency window used for visualization of the topography on the right (0.75–2.5 Sec, 10–20 Hz). The topography shows channel-wise average t-values extracted from this window, illustrating the spatial distribution of the alpha/beta effect across the scalp. (**B**) Anterior alpha/beta power reductions predicted by encoding quality, saccade count, and their interaction. LMM was constructed on average power within the time-frequency cluster identified in Fig. 3A, with encoding quality, saccade count, and their interaction included as predictors. None of the effects survived FDR correction across time, indicating that, unlike posterior alpha/beta activity, anterior alpha/beta power was not significantly associated with encoding quality, saccade count, or their interaction.
